# Detection of *Enterococcus cecorum* in broiler breeders and eggs: a potential source of chick exposure

**DOI:** 10.64898/2026.12.09.772773

**Authors:** Muhammad Wajeeh Ul Hassan, Renata R. Gomes, Lisa R. Bielke

**Affiliations:** Prestage Department of Poultry Science, North Carolina State University, Raleigh, NC 27607; Department of Animal Science, Federal University of Goiás (UFG), Goiânia, GO, 74690-900, Brazil

**Author notes:** Primary audience: Flock Supervisors, Veterinarians, Animal Scientists, Researchers.

**Keywords:** *Enterococcus cecorum*, broiler, microbiome, disease, hatchlings

## Abstract

*Enterococcus cecorum* causes septicemia and locomotor disease in broilers, yet how chicks first acquire the organism remains poorly understood despite reports of yolk sac detection and established horizontal spread. We used 16S rRNA gene sequencing to detect and characterize the distribution and relative abundance of *Enterococcus*, and of *E. cecorum* specifically, in ten 47-week-old broiler breeder hens and their eggs (Experiment 1), sampling the ceca, small intestine, reproductive tract, cloaca, eggshell, and nest. Experiment 2 described early chick gut colonization using whole intestines at day of hatch (DOH) and ceca at days 3 and 10. In hens, *Enterococcus* comprised 3.96% of the microbiome, with *E. cecorum* the dominant species. *E. cecorum* was detected at every site, highest in the small intestine and lowest in the ceca where only this difference was significant (P = 0.0372). Given few birds and wide between-bird variation, nonsignificant differences elsewhere do not imply uniform distribution. In chicks, *Enterococcus* was present at hatch (2.45%) and in the ceca at day 3 (2.98%) and day 10 (9.50%), indicating early gut colonization. Because DOH samples pooled several compartments, these are stage-wise snapshots rather than a single-compartment time course. As chick data were genus-level and from a separate flock, they describe *Enterococcus* colonization, not *E. cecorum* transmission. Overall, *E. cecorum* presence across intestinal, cloacal, reproductive, eggshell, and nest sites suggests that breeder and egg associated reservoirs are plausible sources of early-life exposure. Future work should apply paired breeder-egg-chick sampling with strain resolved genomics to test transmission directly.

**IMPORTANCE:** *Enterococcus cecorum* is a growing problem for the broiler industry. Once considered a harmless gut bacterium, it now causes lameness, spinal infections, and deaths in young chickens, leading to welfare problems and economic losses for producers worldwide. Most control efforts focus on halting spread between birds in the barn, but it is still unclear where chicks first pick up the organism. In this study, we found *E. cecorum* in the intestines, cloaca, and reproductive tract of breeder hens, as well as on eggshells and in nest material. We also found *Enterococcus* in the gut of newly hatched chicks. These results do not prove that hens pass the bacterium to their chicks, but they show that the breeder flock and its eggs are possible sources of early exposure. This suggests that breeder management and egg hygiene deserve attention alongside on-farm biosecurity when trying to control the disease.

## INTRODUCTION

*Enterococcus cecorum* is a Gram-positive coccus first recovered from the ceca of chickens in 1983 and originally classified as *Streptococcus cecorum* before being reassigned to the genus *Enterococcus* [1,2]. For many years it was regarded as a harmless lactic acid-producing commensal that becomes a dominant member of the intestinal microbiota in healthy chickens by about twelve weeks of age. The organism has since been reported in turkeys, pigeons, and several mammals, including cattle, pigs, and horses [1,3–5]. Early clinical reports were rare and mostly involved immunocompromised humans, but the bacterium has gradually come to be recognized as an important poultry pathogen capable of causing severe disease [6–8]. Particular strains are now linked to skeletal lesions, septicemia, and chondronecrosis in broilers, as well as disease in racing pigeons and ducks, which sets current outbreaks apart from the organism’s earlier benign reputation [9–11].

*E. cecorum* associated lameness was first reported in Scotland and the Netherlands in 2002, since then, the bacterium has become an endemic cause of regional epidemics, producing osteomyelitis, spondylitis, and septicemia in poultry worldwide [6,12,13]. Affected flocks commonly show enterococcal spondylitis (ES), in which lesions of the free thoracic vertebra and femoral head compress the spinal cord and cause hind limb paresis, with mortality reaching about 15% [10,13]. These losses come largely from carcass condemnation at processing and have been documented in the United States, Canada, Europe, Iran, and South Africa [14–18]. Whereas early reports mainly described clinical illness in birds near market age, more virulent strains now cause septicemia and raised mortality in chicks as young as one to two weeks [8,13,19].

Disease usually follows a two-stage course, It begins with an early, often subclinical septicemic phase that may produce pericarditis and perihepatitis, and later progress to a chronic skeletal phase marked by spondylitis of the free thoracic vertebra and femoral head necrosis [19,20]. Compression of the spinal cord produces symmetrical paraparesis or paralysis, often called “kinky back”, in which birds sit on their hocks with their legs extended forward [6,21]. This term is considered misleading, since it is also applied to spondylolisthesis, a genetic vertebral malformation with overlapping signs [10]. Because gross lesions resemble those of other bacterial infections, definite diagnosis requires isolating the organism from lesions, with osteomyelitis of the free thoracic vertebra regarded as a distinctive feature [14,22]. Pathogenic strains form clonal lineages that are genetically distinct from commensal strains, with smaller genomes, unique CRISPR-Cas regions, and specific virulence traits, although the full pathophysiology remains unclear [23–25].

Investigations into the epidemiology of *E. cecorum* have not provided convincing evidence of direct parent-to-offspring transmission. Molecular investigations detected *E. cecorum* in breeder cloacal and internal tissues but not in hatchery air or dead-in-shell eggs, and the wide genetic diversity among outbreak strains argued against a shared origin [19,26,27]. Pulsed-field gel electrophoresis (PFGE) analysis showed that breeder isolates differed from strains in broiler spinal lesions, and experimentally infected breeders did not pass the organism to eggs or embryos [16,28]. More recent work, however, points to occasional early exposure. *E. cecorum* has been recovered from chick papers, indicating contact soon after hatch that is later amplified by fecal spread within the flock [29], and highly sensitive culture has identified clonally identical strains in hatchery residues and broiler spinal lesions from the same production cycle [30]. Other studies could not recover the organism from yolk contents or embryos [31]. Overall, horizontal spread appears prominent, but early transfer from breeders to progeny cannot be excluded.

Given these gaps, the present study was therefore undertaken to detect *Enterococcus* species and *E. cecorum* in particular, and to determine their relative abundance in broiler breeder hens, their eggs, environment, day-of-hatch chicks, and early life chicks using 16S rRNA sequencing. Characterizing how the organism is distributed across these stages provides a necessary basis for understanding its epidemiology and for guiding future work on its transmission and control.

## MATERIALS AND METHODS

### Overview of experimental design

A total of two experiments, Exp. 1 and Exp. 2, were completed with Exp. 1 being completed at the Chicken Education Unit at North Carolina State University, Raleigh and Exp. 2 at Ohio Agricultural Research and Development Center (OARDC) in Wooster, Ohio. Experiment 1 was carried out under an IACUC-approved protocol at North Carolina State University, and Experiment 2 was conducted under a protocol approved by The Ohio State University Institutional Animal Care and Use Committee.

For experiment 2, Ross 708 fertile broiler eggs were obtained from a local hatchery and incubated in a single-stage incubator (Natureform Inc., Jacksonville, FL, USA) until embryonic day 18 (E18). Fertility was confirmed at E18 by candling prior to further handling. Eggs were then transferred to benchtop hatchers (Hova-Bator model 1602N, Savannah, GA, USA) that had been disinfected with 10% bleach prior to use. To avoid overcrowding, a maximum of 30 eggs were placed in each hatcher. Eggs were allocated across three independent hatchers for a total of 12 hatchers used throughout the experiment. All hatchers were operated under standard commercial incubation temperature and relative humidity conditions **[32]**.

### Sample Collection

#### Experiment 1

Ten alive and active 47-week-old Ross 708 broiler breeder hens were randomly selected from a single flock kept under standard management at the Chicken Education Unit, North Carolina State University (Raleigh, NC, USA). Hens were fed a conventional breeder diet with ad-libitum access to water, and all procedures followed an IACUC-approved protocol at North Carolina State University. Hens were euthanized by cervical dislocation and placed on a sterile surface for sampling. All instruments were autoclaved at 121 °C for 30 min beforehand and were wiped with 70% ethanol and flamed during sampling. A separate set of instruments was used for each bird and each tissue, and gloves were changed between samples. Although strict aseptic procedures were followed, contamination during sample collection cannot be fully excluded, particularly for low-biomass swab samples. From each hen, we collected cecal and small intestinal contents, swabs of the cloaca, reproductive tract and eggshell, and nest material. Samples were transported on ice to the Prestage Department of Poultry Science, North Carolina State University, placed in sterile saline, and stored at −80 °C until DNA extraction and 16S rRNA gene sequencing at the UNC Microbiome Core, University of North Carolina at Chapel Hill (Chapel Hill, NC, USA).

#### Experiment 2

Immediately after hatch, chicks from the three hatchers were combined into a single group, and 20 chicks were randomly selected for day-of-hatch (DOH) sampling. From two chicks, equal tissue weights of the upper ileum, lower ileum, and ceca were aseptically excised and pooled to generate one composite sample (n = 10). Each sample was placed into a 1.5 mL microcentrifuge tube and flash-frozen in liquid nitrogen. The remaining chicks were transferred to wire-floor brooder battery cages, which were lined with paper to promote contact with fecal material. Brooding temperatures appropriate for age were maintained with continuous lighting for the first 7 d, followed by the introduction of 1 h of darkness through d 10. Chicks were provided diet that was formulated to meet nutritional needs, with all feed sourced from a single batch for the duration of the study.

At 3 d post-hatch (3 d), 20 chicks were euthanized via cervical dislocation for cecal microbiome analysis, with ceca from two chicks pooled to form a single sample (n = 10). Samples were collected aseptically and preserved as described for DOH collections. At 10 d of age (10 d), when chicks were larger and cecal digesta volume was increased, 12 chicks were sampled individually using the same collection procedures applied at 3 d.

It should be noted that the chick data in Experiment 2 were generated in an earlier study by our group at the Ohio Agricultural Research and Development Center, The Ohio State University (Wooster, OH, USA), before the laboratory moved to North Carolina State University, where Experiment 1 was conducted. These chicks came from a different source population and were not progeny of the breeder hens sampled in Experiment 1. Only the breeder hens were newly sampled for the present study. The existing chick dataset (day of hatch, day 3 and day 10) was used to describe early *Enterococcus* colonization of the gut.

#### Experiment 1—DNA isolation

Samples were transferred to a 2 mL tube containing 200 mg of 106/500 μm glass beads (Sigma, St. Louis, MO) and 0.6 mL of Qiagen ATL buffer (Hilden, Germany). The suspension was agitated for 10 minutes on a digital vortex mixer at 3000 rpm and supplemented with 60 mg/mL lysozyme (Thermo Scientific, Rockford, IL). The suspension was incubated at 37 °C for 1 h and supplemented with 600 IU of Qiagen proteinase K, followed by a 70 °C incubation for 1 h. After centrifugation for 3 min, 0.5 mL of supernatant and 0.5 mL of Qiagen AL buffer were incubated at 70 °C for 10 min. The supernatant was then aspirated and transferred to a new tube containing 0.5 mL of ethanol. DNA was purified using a standard on-column purification method with Qiagen buffers AW1 and AW2 as washing agents and eluted in DNase-free water [33,34]. The DNA was quantified using Invitrogen Quant-iT PicoGreen dsDNA Reagent (P7581).

#### Experiment 2—DNA isolation

All samples were kept on ice or chilled surfaces during processing. DNA from DOH samples was extracted using a modified protocol based on Uronis et al. [35], with additional purification steps to reduce bile and yolk contamination. After lysis with 10% SDS, 500 μL of phenol:chloroform:isoamyl alcohol (VWR International, Radnor, PA, USA) and 0.2 g of 0.1 mm zirconium beads (BioSpec Products, Bartlesville, OK, USA) were added, and samples were bead-beaten for three 1-min intervals. DNA was precipitated overnight at −20 °C and purified with the QIAamp DNA Stool Mini Kit (Qiagen, Valencia, CA, USA). Cecal DNA was extracted with the same kit following Yu and Morrison [36]. DNA concentration and purity (260/280 and 260/230 ratios) were measured on a Synergy HTX multi-mode plate reader (BioTek, Winooski, VT, USA).

#### Experiment 1— 16S rRNA amplicon sequencing

Following DNA extraction, 12.5 ng of total DNA were amplified using universal primers targeting the V4 region of the bacterial 16S rRNA gene. Primer sequences contained overhang adapters appended to the 5’ end of each primer for compatibility with the Illumina sequencing platform. The primers used were F515/R806. Master mixes contained 12.5 ng of total DNA, 0.5 μM of each primer, and 2x KAPA HiFi HotStart ReadyMix (KAPA Biosystems, Wilmington, MA). The thermal profile for the amplification of each sample had an initial denaturing step at 95°C for 3 minutes, followed by cycling of denaturing at 95°C for 30 seconds, annealing at 55°C for 30 seconds, and a 30-second extension at 72°C (25 cycles), a 5-minute extension at 72°C and a final hold at 4°C. Each 16S amplicon was purified using the AMPure XP reagent (Beckman Coulter, Indianapolis, IN). In the next step, each sample was amplified using a limited cycle PCR program, adding Illumina sequencing adapters and dual-index barcodes (index 1(i7) and index 2(i5)) (Illumina, San Diego, CA) to the amplicon target. The final libraries were again purified using the AMPure XP reagent (Beckman Coulter), quantified, and normalized before pooling. The DNA library pool was then denatured with NaOH, diluted with hybridization buffer, and heat-denatured before loading on the MiSeq 2000 reagent cartridge (Illumina) and the MiSeq instrument (Illumina). Automated cluster generation and paired–end sequencing with dual reads were performed according to the manufacturer’s instructions [37–39].

Sequencing output from the Illumina MiSeq PE250 platform was converted to fastq format and demultiplexed using Illumina Bcl2Fastq 2.20.0. The resulting paired-end reads were processed using QIIME 2 2024.5. Index and linker primer sequences were trimmed using the QIIME 2 invocation of Cutadapt. The resulting paired-end reads were processed with DADA2 through QIIME2 including merging paired ends, quality filtering, error correction, and chimera detection. Taxa were assigned using QIIME 2 (v2024.5.0) via the q2-feature-classifier plugin (classify-sklearn, naïve Bayes) with q2-gg2 plugins against the Greengenes2 database (v2022.5), at a confidence threshold of 0.7. Species level labels therefore represent 16S-based taxonomic assignments and were not confirmed by strain-level or culture-based methods.

Raw taxonomic labels were shortened to standard binomial names. Greengenes2 appends suffixes such as _B, _E, and _I to distinguish genus-level groups within *Enterococcus*, therefore, these are database qualifiers, not recognized taxonomic names. Database-specific species (i.e. *Enterococcus*_E *cecorum*, *Enterococcus*_E *columbae*, *Enterococcus*_I_359104 *alcedinis*, and *Enterococcus*_I_359104 *aquimarinus*) are simplified to standard binomial nomenclature (*E. cecorum*, *E. columbae*, *E. alcedinis* and *E. aquimarinus*) throughout the article. The sequencing dataset for experiment 1 is available at Sequence Read Archive under BioProject accession number PRJNA1467713.

#### Experiment 2— 16S rRNA amplicon sequencing

For library preparation, 5 ng of DNA was randomly allocated to one of four 96-well plates, each containing three Milli-Q water blanks as negative controls and three wells for each bacterial isolate as positive controls. Library preparation and 2 × 300 bp paired-end sequencing were performed on an Illumina MiSeq platform (Illumina, San Diego, CA) at the Ohio State University Molecular and Cellular Imaging Center. Amplification targeted the V4 region of the 16S rRNA gene using primers 515F (GTGYCAGCMGCCGCGGTAA) and 806R (GGACTACHVGGGTWTCTAAT) [40].

Following sequence quality assessment, a total of 149,386,202 pass-filtered reads were generated across four Illumina MiSeq runs, representing all libraries prepared for this study. Raw FASTQ files from the four runs were combined, primers and spacers were removed using Cutadapt, and the processed sequences were imported into the QIIME2 platform [41], an updated framework derived from QIIME 1.9.0 [42], that supports metadata incorporating time points and biological variables. After demultiplexing, sequence quality control and feature table construction were performed using the DADA2 pipeline implemented within QIIME2 [43]. Filtering criteria included a minimum read length of 200 base pairs, a mean quality score threshold of 20, zero barcode mismatches, exclusion of reads with two or more nucleotide mismatches, and removal of chimeric sequences. High-quality sequences were grouped into features to generate a feature table using the q2-feature-classifier plugin, with taxonomic assignment performed against the Greengenes 13.8 reference database and taxonomy for this experiment could only be evaluated at the genus level. The resulting feature table, analogous to an operational taxonomic unit (OTU) table, recorded the frequency of each sequence variant detected within each sample. The sequencing dataset for experiment 2 is available at Sequence Read Archive under BioProject accession number PRJNA552855.

#### Experiment 1— Statistical Analysis

Statistical analyses were conducted to assess differences in the relative abundance of *Enterococcus* among sample types. Amplicon sequencing data obtained from Illumina 16S rRNA gene sequencing were processed using QIIME2, and taxonomy files were visualized with QIIME2 View. Relative abundance of amplicon sequencing variants (ASVs) across anatomical sites was analyzed using a linear mixed model fitted by restricted maximum likelihood (REML) in JMP (version 19.0.3; SAS Institute Inc., Cary, NC, USA), with anatomical site as a fixed effect and individual hen as a random effect to account for the non-independence of multiple samples collected from the same bird. The overall effect of anatomical sites was assessed using fixed-effect F-tests, and pairwise differences among sites were evaluated using Tukey’s HSD test applied to least-squares mean (LSMeans) from the same model. Significance was set at P ≤ 0.05.

#### Experiment 2— Statistical Analysis

Analysis of variance (ANOVA) and mean comparisons were conducted using Tukey’s honestly significant difference (HSD) test to detect temporal changes in the relative abundance of operational taxonomic units (OTUs) (JMP 12.2.0; SAS Institute Inc.). Statistical significance was defined as *P* ≤ 0.05, while values of *P* ≤ 0.10 were interpreted as indicating a statistical trend.

## RESULTS

### Relative Abundance of Enterococcus in Hen Samples (Exp. 1)

Relative abundance of *Enterococcus* was evaluated at the genus and species levels using taxonomic profiles visualized in QIIME2. At the genus level, three *Enterococcus* lineages were detected, including *Enterococcus*_E, *Enterococcus*_B, and *Enterococcus*_I_359104 Table 1. *Enterococcus* genus was determined to be (3.96%) of all the bacteria across all samples, with *Enterococcus*_E (3.21%), *Enterococcus*_B (0.74%) and *Enterococcus*_I_359104 (0.01%) of all the bacteria. Among these, *Enterococcus*_E was the predominant lineage, representing 81.05% of the total *Enterococcus* abundance, followed by *Enterococcus*_B (18.76%), whereas *Enterococcus*_I_359104 contributed only a minor fraction (0.19%). Genus-level distribution patterns indicated that *Enterococcus*_E was most abundant in the small intestine (9.35%), with lower but detectable relative abundances observed in nest material (2.95%), cloacal samples (2.59%), eggs (1.91%), and the reproductive tract (1.67%) Table 1. In contrast, cecal samples exhibited minimal relative abundance of *Enterococcus*_E (0.05%). These results demonstrate variable distribution of *Enterococcus* across gastrointestinal, reproductive, and environmental sample types.

**Table 1.**
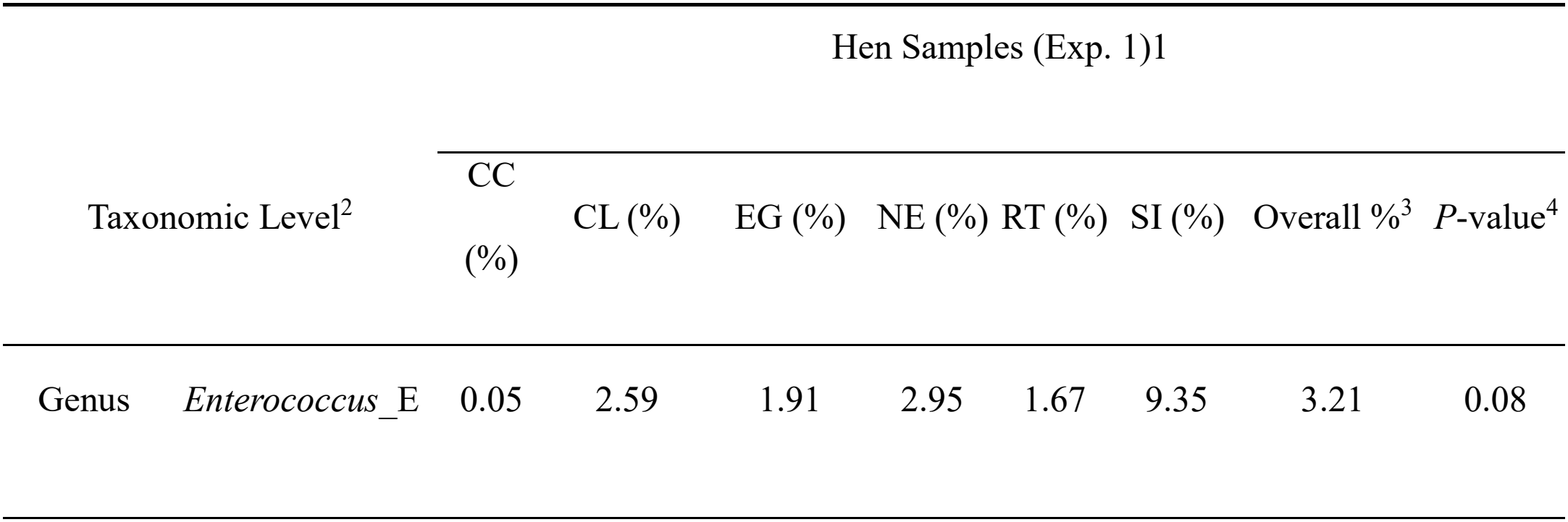
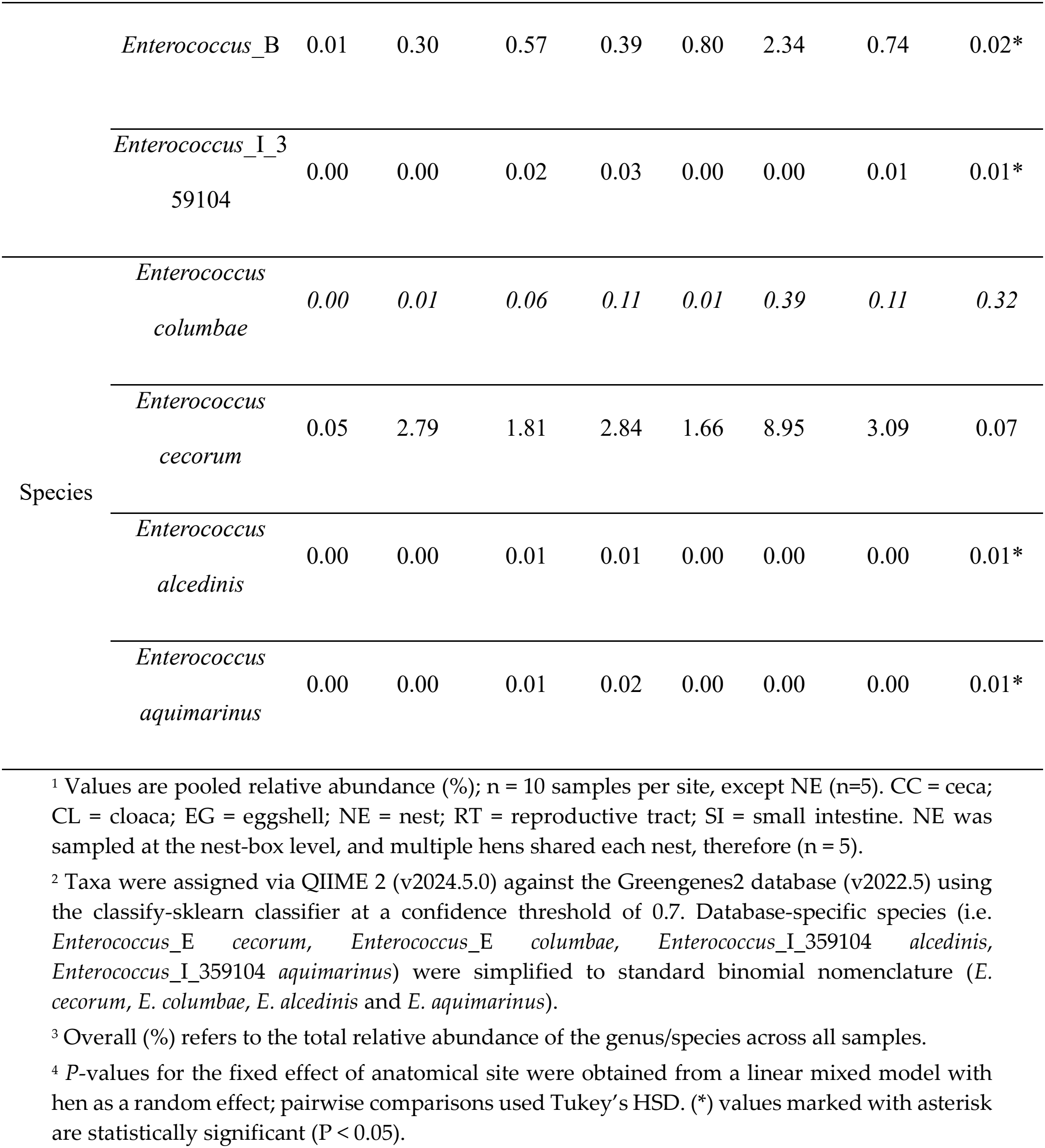
Relative abundance (%) of *Enterococcus* genera and species across sample types.

|  |  | Hen Samples (Exp. 1)1 |  |  |  |  |  |  |  |
| Taxonomic Level<sup>2</sup> |  | CC (%) | CL (%) | EG (%) | NE (%) | RT (%) | SI (%) | Overall %<sup>3</sup> | *P*-value<sup>4</sup> |
|---|---|---|---|---|---|---|---|---|---|
| Genus | *Enterococcus*_E | 0.05 | 2.59 | 1.91 | 2.95 | 1.67 | 9.35 | 3.21 | 0.08 |
|  | *Enterococcus*_B | 0.01 | 0.30 | 0.57 | 0.39 | 0.80 | 2.34 | 0.74 | 0.02* |
|  | *Enterococcus*_I_359104 | 0.00 | 0.00 | 0.02 | 0.03 | 0.00 | 0.00 | 0.01 | 0.01* |
| Species | *Enterococcus columbae* | *0.00* | *0.01* | *0.06* | *0.11* | *0.01* | *0.39* | *0.11* | *0.32* |
|  | *Enterococcus cecorum* | 0.05 | 2.79 | 1.81 | 2.84 | 1.66 | 8.95 | 3.09 | 0.07 |
|  | *Enterococcus alcedinis* | 0.00 | 0.00 | 0.01 | 0.01 | 0.00 | 0.00 | 0.00 | 0.01* |
|  | *Enterococcus aquimarinus* | 0.00 | 0.00 | 0.01 | 0.02 | 0.00 | 0.00 | 0.00 | 0.01* |

<sup>1</sup> Values are pooled relative abundance (%); n = 10 samples per site, except NE (n=5). CC = ceca; CL = cloaca; EG = eggshell; NE = nest; RT = reproductive tract; SI = small intestine. NE was sampled at the nest-box level, and multiple hens shared each nest, therefore (n = 5).
<sup>2</sup> Taxa were assigned via QIIME 2 (v2024.5.0) against the Greengenes2 database (v2022.5) using the classify-sklearn classifier at a confidence threshold of 0.7. Database-specific species (i.e. *Enterococcus*\_E *cecorum*, *Enterococcus*\_E *columbae*, *Enterococcus*\_I\_359104 *alcedinis*, *Enterococcus*\_I\_359104 *aquimarinus*) were simplified to standard binomial nomenclature (*E. cecorum*, *E. columbae*, *E. alcedinis* and *E. aquimarinus*).
<sup>3</sup> Overall (%) refers to the total relative abundance of the genus/species across all samples.
<sup>4</sup> *P*-values for the fixed effect of anatomical site were obtained from a linear mixed model with hen as a random effect; pairwise comparisons used Tukey’s HSD. (\*) values marked with asterisk are statistically significant (P < 0.05).

Table 2 shows that the mean (± SE) relative abundance of *Enterococcus* genera differs across the sampling sites. *Enterococcus*_E showed the greatest overall abundance and was highest in the small intestine (7.87% ± 3.65; n = 10), with elevated mean levels also observed in the cloaca (3.65% ± 1.43; n = 10), nest (3.14% ± 0.59; n = 5), and egg (2.29% ± 0.39; n = 10), followed by the reproductive tract (2.02% ± 1.09; n = 10) and ceca (0.29% ± 0.25; n = 10). In contrast, *Enterococcus*_B occurred at a lower mean abundance across all sites, reaching its highest level in the small intestine (1.73% ± 0.55; n = 10) and remaining ≤1.00% in the reproductive tract (1.00% ± 0.18), cloaca (0.88% ± 0.45), egg (0.69% ± 0.12), and nest (0.47% ± 0.13), with minimal abundance in the ceca (0.01% ± 0.00). *Enterococcus*_I_359104 was rarely detected, with trace mean abundance signal in ceca, cloaca, reproductive tract, and small intestine. Notably, the large dispersion of *Enterococcus*_E particularly in small intestine (SD=11.55), indicates substantial inter-individual variation among samples.

**Table 2.** Mean (± SE) relative abundance (%) of *Enterococcus* genera (Exp. 1).

| Genus | Metric<sup>1</sup> | CC (%) | CL (%) | EG (%) | NE (%) | RT (%) | SI (%) | *P*-value<sup>2</sup> |
|---|---|---|---|---|---|---|---|---|
|  | n | 10 | 10 | 10 | 5 | 10 | 10 | - |
| *Enterococcus*_E | Mean ± SE | 0.29 ± 0.25 | 3.65 ± 1.43 | 2.29 ± 0.39 | 3.14 ± 0.59 | 2.02 ± 1.09 | 7.87 ± 3.65 | 0.08 |
| *Enterococcus*_B | Mean ± SE | 0.01 ± 0.00 | 0.88 ± 0.45 | 0.69 ± 0.12 | 0.47 ± 0.13 | 1.00 ± 0.18 | 1.73 ± 0.55 | 0.02* |
| *Enterococcus*_I_359104 | Mean ± SE | 0.00 ± 0.00 | 0.00 ± 0.00 | 0.02 ± 0.01 | 0.02 ± 0.01 | 0.00 ± 0.00 | 0.00 ± 0.00 | 0.01* |

<sup>1</sup> Values represent mean ± standard error (SE) of relative abundance (%) calculated per sample across anatomical and environmental sampling sites where (n) indicates the number of biological replicates. CC = ceca; CL = cloaca; EG = eggshell; NE = nest; RT = reproductive tract; SI = small intestine. NE was sampled at the nest-box level, and multiple hens shared each nest, therefore (n = 5).
<sup>2</sup> *P*-values for the fixed effect of anatomical site were obtained from a linear mixed model with hen as a random effect; pairwise comparisons used Tukey’s HSD. (\*) values marked with asterisk are statistically significant (*P* < 0.05).

At the species level, *Enterococcus* accounted for a total relative abundance of 3.21% of the bacterial community. Four *Enterococcus* lineages were detected, including *Enterococcus*_E *columbae* (0.113%), *Enterococcus*_E *cecorum* (3.09%), *Enterococcus*_I_359104 *alcedinis* (0.003%), and *Enterococcus*_I_359104 *aquimarinus* (0.005%) relative to all bacteria. Among these species, *E. cecorum* was the dominant lineage, representing 96.24% of the total *Enterococcus* population, followed by *E. columbae* (3.52%), *E. alcedinis* (0.10%), and *E. aquimarinus* (0.14%) Table 1. Species-level distribution patterns showed that *E. cecorum* was most abundant in the small intestine (8.95%), whereas *E. columbae* was detected only in the small intestine at a lower relative abundance (0.39%), with the remaining species not detected in this tissue. In addition, *E. cecorum* was present across all sampled sites, including the ceca (0.05%), cloaca (2.79%), eggs (1.81%), nest material (2.84%), and the reproductive tract (1.66%). *E. columbae* was detected at lower levels alongside *E. cecorum* in these sites, with relative abundances of 0.01% in the cloaca, 0.06% in eggs, 0.11% in nest material, and 0.01% in the reproductive tract and negligible in the ceca (0.00%). The remaining species, *E. alcedinis* and *E. aquimarinus*, were detected only at trace levels in eggs and nest samples, at 0.01% and 0.01% for *E. alcedinis*, and 0.01% and 0.02% for *E. aquimarinus*, respectively (Table 1).

Table 3 represents the mean (± SE) relative abundance of *Enterococcus* species. *E. cecorum* is the dominant species and shows the highest abundance in the small intestine (7.53% ± 3.39; n = 10), with a standard deviation of (SD ≈ 10.73) with elevated mean levels also observed in cloaca (3.64% ± 1.43; n = 10), nest (3.04% ± 0.57; n = 5), and egg (2.21% ± 0.37; n = 10), followed by the reproductive tract (2.00% ± 1.08; n = 10) and ceca (0.29% ± 0.25; n = 10). In contrast, *E. columbae* occurred at substantially lower mean abundance across all sites, reaching its highest level in the small intestine (0.35% ± 0.28; n = 10) and remaining ≤ 0.1% in the cloaca (0.01% ± 0.00), egg (0.08% ± 0.03), nest (0.11% ± 0.04), and reproductive tract (0.01% ± 0.01), with no detectable signal in the ceca. Species belonging to the *E. alcedinis* lineage were rare, with *E. alcedinis* detected only at trace levels in the egg (0.01% ± 0.00) and nest (0.01% ± 0.00), and *E. aquimarinus* detected at similarly low abundance in egg (0.01% ± 0.00) and nest (0.02% ± 0.00), with no measurable presence in ceca, cloaca, reproductive tract, or small intestine.

**Table 3.**
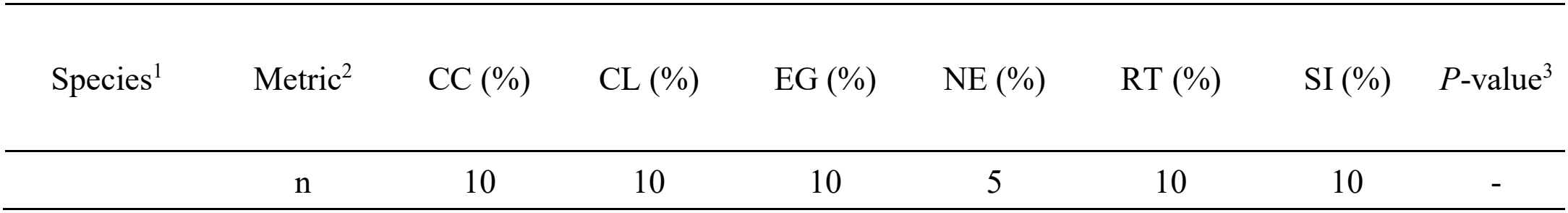
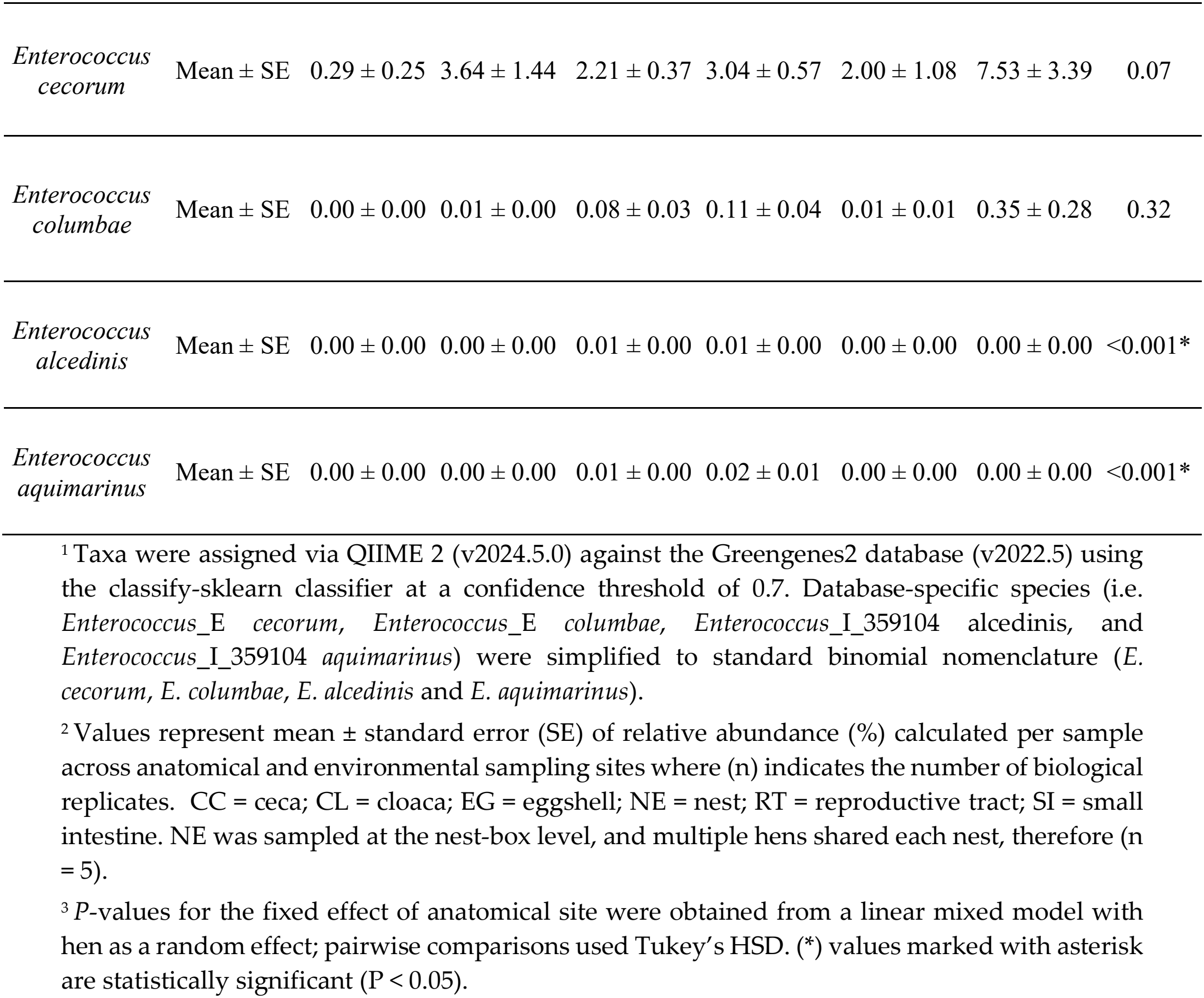
Mean (± SE) relative abundance (%) of *Enterococcus* species (Exp. 1).

| Species<sup>1</sup> | Metric<sup>2</sup> | CC (%) | CL (%) | EG (%) | NE (%) | RT (%) | SI (%) | *P*-value<sup>3</sup> |
|---|---|---|---|---|---|---|---|---|
|  | n | 10 | 10 | 10 | 5 | 10 | 10 | - |
| *Enterococcus cecorum* | Mean ± SE | 0.29 ± 0.25 | 3.64 ± 1.44 | 2.21 ± 0.37 | 3.04 ± 0.57 | 2.00 ± 1.08 | 7.53 ± 3.39 | 0.07 |
| *Enterococcus columbae* | Mean ± SE | 0.00 ± 0.00 | 0.01 ± 0.00 | 0.08 ± 0.03 | 0.11 ± 0.04 | 0.01 ± 0.01 | 0.35 ± 0.28 | 0.32 |
| *Enterococcus alcedinis* | Mean ± SE | 0.00 ± 0.00 | 0.00 ± 0.00 | 0.01 ± 0.00 | 0.01 ± 0.00 | 0.00 ± 0.00 | 0.00 ± 0.00 | <0.001* |
| *Enterococcus aquimarinus* | Mean ± SE | 0.00 ± 0.00 | 0.00 ± 0.00 | 0.01 ± 0.00 | 0.02 ± 0.01 | 0.00 ± 0.00 | 0.00 ± 0.00 | <0.001* |

<sup>1</sup> Taxa were assigned via QIIME 2 (v2024.5.0) against the Greengenes2 database (v2022.5) using the classify-sklearn classifier at a confidence threshold of 0.7. Database-specific species (i.e. *Enterococcus*\_E *cecorum*, *Enterococcus*\_E *columbae*, *Enterococcus*\_I\_359104 alcedinis, and *Enterococcus*\_I\_359104 *aquimarinus*) were simplified to standard binomial nomenclature (*E. cecorum*, *E. columbae*, *E. alcedinis* and *E. aquimarinus*).
<sup>2</sup> Values represent mean ± standard error (SE) of relative abundance (%) calculated per sample across anatomical and environmental sampling sites where (n) indicates the number of biological replicates. CC = ceca; CL = cloaca; EG = eggshell; NE = nest; RT = reproductive tract; SI = small intestine. NE was sampled at the nest-box level, and multiple hens shared each nest, therefore (n = 5).
<sup>3</sup> *P*-values for the fixed effect of anatomical site were obtained from a linear mixed model with hen as a random effect; pairwise comparisons used Tukey’s HSD. (\*) values marked with asterisk are statistically significant (P < 0.05).

At the genus level, the linear mixed model showed a significant effect of anatomical site for *Enterococcus*_I_359104 (*P* = 0.01) and *Enterococcus*_B (*P* = 0.02), whereas *Enterococcus*_E showed no significant site effect (*P* = 0.0798). Tukey’s HSD revealed that this overall pattern was driven primarily by *Enterococcus*_E enrichment in the small intestine, which was significantly higher than in the ceca (mean difference = 7.58, adjusted *P* = 0.041), while all other site comparisons for *Enterococcus*_E, including cloaca, eggs, nest, and reproductive tract, were not significant (all adjusted *P* > 0.05). In contrast, *Enterococcus*_B was also significantly higher in the small intestine than in the ceca, and no other site comparisons were significant. *Enterococcus*_I_359104 being ≤ 0.003% overall, is statistically unsignificant Table 2.

At the species level (Table 3), the linear mixed model indicated a significant effect of sample origin for both *E. alcedinis* (*P* ≤ 0.001) and *E. aquimarinus* (*P* ≤ 0.001). However, both species were present at very low relative abundance (≤ 0.005%), suggesting limited biological relevance. On the other hand, *E. columbae* exhibited no significant variation between sample sources (*P* = 0.316), and *E. cecorum* only had a modest site effect (*P* = 0.0736). Tukey’s HSD showed that *E. cecorum* was significantly higher in the small intestine than in the ceca (mean difference = 7.23, adjusted *P* = 0.0372), while no significant differences were found between the small intestine and the cloaca, eggs, nest, or reproductive tract (all adjusted *P* > 0.05). These findings indicate that *Enterococcus* species differed in their spatial patterns as no significant site effect was detected for *E. columbae* or *E. cecorum,* whereas the I_359104 lineages (*E. alcedinis* and *E*. *aquimarinus*) showed significant differences among sites, albeit at very low relative abundances.

### Relative Abundance of Enterococcus in chick Samples (Exp. 2)

The relative abundance was only possible to be evaluated at the genus level. *Enterococcus* was detected at hatch and through the first 10 d of life. At day-of-hatch (DOH), when the upper ileum, lower ileum, and ceca were combined as whole-GIT samples, the genus *Enterococcus* represented 2.45 ± 1.16% (*P* = 0.08). This shows that *Enterococcus* was among the top Gram-positive bacteria present immediately after hatch. This value reflects simultaneous colonization of both ileal and cecal compartments, since intestinal segments were pooled at hatch. By 3 days of age, analysis of the cecal samples showed *Enterococcus* representing 2.98 ± 0.58% (*P* > 0.05) of the cecal microbiota, and at 10 days it comprised 9.50 ± 7.60% (P > 0.05), with considerable inter-bird variability. It should be noted that the DOH samples represent pooled whole-GIT compartments, whereas the D3 and D10 samples are cecal only; consequently, the higher relative abundance observed at D10 cannot be interpreted as a direct longitudinal increase within the same anatomical site but reflects the *Enterococcus* proportion within the maturing cecal community (Table 4).

**Table 4.** Relative abundance (%) of the genus *Enterococcus* across chick samples (Experiment 2).

| Samples<sup>2</sup> | Genus *Enterococcus*<sup>1</sup> |
|---|---|
| DOH | 2.45 ± 1.16 |
| 3-D Ceca | 2.98 ± 0.58 |
| 10-D Ceca | 9.50 ± 7.60 |

<sup>1</sup> Values are mean ± SD of relative abundance, expressed as the percentage of total 16S rRNA gene sequences. At DOH and 3 d, each sample was a composite of 2 chicks (n = 10 composite samples per time point); at 10 d, chicks were sampled individually (n = 12). Relative abundance could be resolved only to the genus level.
<sup>2</sup> DOH = day of hatch, composite of upper ileum, lower ileum, and ceca; 3-D Ceca = cecal contents collected on d 3 post-hatch; 10-D Ceca = cecal contents collected on d 10 post-hatch.

## DISCUSSION

The objective of this study was to detect *Enterococcus cecorum* and characterize its distribution across broiler breeder hens and their eggs, and to describe early *Enterococcus* colonization of the day-of-hatch (DOH) chick gut, in light of the growing importance of this organism as a pathogen in commercial broiler production. Having a commensal background, this bacterium is now well recognized for causing serious skeletal diseases, including bacterial chondronecrosis with osteomyelitis and enterococcal spondylitis (ES), a condition involving infection of the free thoracic vertebra with the adjacent notarium or synsacrum that leads to spinal cord compression, lameness, and abnormal posture in affected birds.

While its clinical impact has been studied extensively, much less is known about how chicks first become colonized, and earlier efforts to determine whether *E. cecorum* is passed from hens to their offspring have produced inconsistent and inconclusive results [16,26].

Recently, researchers have identified identical clones of pathogenic *E. cecorum* strains in hatchery residues and in spinal lesions of broilers **[30]**. The fact that disease often appears in birds at a young age raises the possibility that exposure occurs very early, possibly before or during hatch, making it important to determine where breeder hens and their environment may harbor *E. cecorum* relevant to early-life exposure of their progeny.

Initial studies report *Enterococcus* succession in broiler hens, and that mature hens older than twelve weeks relatively carry more *E. cecorum* than other *Enterococcus* spp. [44]. Our study supports the claim, as we found *E. cecorum* to be the most prominent across all hen samples, albeit at different frequencies among sites. Other *Enterococcus* species were detected at lower relative abundances (*E. columbae)* or restricted to environmental niches *(E. alcedinis* and *E. aquimarinus)*, indicating that *E. cecorum* was the most dominant *Enterococcus* species across both hen-associated and egg-associated sample sites and was not anatomically restricted within hens. In breeder hens, *E. cecorum* was not restricted to the intestinal tract but was consistently detected across all biological and environmental interfaces associated with maternal transfer. It is important to note that these data represent the natural occurrence of *Enterococcus* in breeder hens and eggs and no experimental *Enterococcus* was provided. We detected *E. cecorum* not only in the intestinal tract, but also in the cloaca, reproductive tract, eggshells, and nest material. These are the same sites through which bacteria are known to move from the hen to the egg during and after laying. Finding *E. cecorum* in both the cloaca (3.64 ± 1.44%) and reproductive tract (2.00 ± 1.08%) is of particular interest because these tissues come into direct contact with the egg before it is laid, while its presence on eggshells and in the nest provides an additional opportunity for exposure during incubation and hatch.

Within the gastrointestinal tract of hens, *E. cecorum* was most abundant in the small intestine (7.53 ± 3.39%). Although the overall effect of anatomical site was not significant (*P* = 0.0736), the small intestine showed significantly higher abundance than the ceca in pairwise comparison (*P* adj = 0.0372, Tukey’s HSD), whereas no significant differences were detected between the small intestine and the cloaca, eggs, nest material, or reproductive tract (*P* adj > 0.05). This distribution pattern is consistent with a bacterium positioned at sites relevant to shedding and egg contamination rather than confined to the anaerobic cecal environment. The small intestine is a major site between the digesta and the cloaca, and the higher relative abundance of *E. cecorum* in the small intestine is compatible with, but our study does not provide definite proof of its movement toward the cloaca and egg surface. In contrast, the relatively low abundance in the ceca (0.29 ± 0.25%) suggests that *E. cecorum* in breeder hens was distributed unevenly within the GIT, being concentrated in the small intestine rather than the ceca. Overall, *E. cecorum* was detected across cecal, cloacal, egg, nest, reproductive, and small intestinal samples, with relative abundance varying among sites.

The day-of-hatch chick data showed that *Enterococcus* was detectable at day of hatch, representing approximately 2.5% of the total bacterial community when ileal and cecal compartments were combined. Because these samples were collected immediately after hatch, before prolonged environmental exposure, the detection of *Enterococcus* at this time point is compatible with seeding at or before hatch, although it does not establish the source. Following hatch, *Enterococcus* was detected in the chick ceca at approximately 3% at day 3 and 9.5% at day 10; because the day-of-hatch samples pooled whole-gastrointestinal compartments whereas the day 3 and day 10 samples were cecal only, therefore, these values represent stage-wise snapshots rather than a direct longitudinal change within a single anatomical site. Importantly, the chick data were resolved only to the genus level, so it was not possible to determine whether *E. cecorum* specifically was present, therefore, these findings describe early *Enterococcus* colonization and cannot be used as evidence of *E. cecorum* vertical transmission.

Taken together, the consistent detection of *E. cecorum* across all sampling sites in the breeder hens, together with early *Enterococcus* colonization of the chick gut, identifies breeder and egg-associated reservoirs that demonstrate a potential maternal route of early-life exposure, but our study falls short of providing definite proof. Earlier studies based on culture or limited molecular genotyping did not detect direct parent-to-offspring transfer and largely discounted a maternal route, while the present data indicates that further strain-resolved investigation is necessary to establish vertical transmission claims. Our findings also suggest that control strategies aimed solely at horizontal transmission may be insufficient, and that breeder and egg associated reservoirs should be considered targets for reducing early-life exposure to *E. cecorum*.

Several methodological differences between the two experiments warrant consideration when interpreting the combined findings. Experiment 1 was generated in the present study, whereas experiment 2 chick data were drawn by the same laboratory using separate birds, at a different institution and time. Therefore, each experiment was processed with the pipeline and reference database appropriate to its original analysis such as taxonomy for Exp.1 was assigned against the Greengenes2 database (v2022.5), while Exp. 2 followed its source publication in using the Greengenes 13.8 database. A further distinction is taxonomic resolution, where Exp. 1 is resolved to the species level while Exp. 2 could only be evaluated at the genus level. To establish a clear connection between maternal and offspring populations, strain-resolved metagenomics would be needed. Our future research is focused on using paired-breeder-egg-chick sampling with strain-level sequencing to distinguish true vertical transmission, building on the distribution patterns shown here for *E. cecorum*.

## CONCLUSIONS

Our study characterized the distribution of *E. cecorum* across breeder hens and their eggs, and early *Enterococcus* colonization of the chick gut, to better understand where young chicks may first encounter the organism. *E. cecorum* was not confined to a single anatomical niche in breeder hens but was detected across the small intestine, cloaca, reproductive tract, eggshell, and nest environment, which are sites that represent plausible reservoirs for early-life exposure of newly hatched chicks. The highest relative abundance occurred in the small intestine and the lowest in the ceca, suggesting that the organism is positioned at sites more relevant to shedding and potential egg contamination than to hindgut persistence. In a separate, genus-level dataset, *Enterococcus* was detected in day-of-hatch chicks and was present in the ceca through the first 10 days of life, consistent with early establishment of the genus in the developing gut. Taken together, these findings identify breeder and egg-associated reservoirs of *E. cecorum* and describe early *Enterococcus* colonization of the chick gut as two complementary lines of evidence compatible with, but not demonstrating, a maternal route of early-life exposure. Because strain-level analysis was not performed, this study does not establish vertical transmission, and confirming such a link remains a goal for future strain-resolved work.

## Author Contributions

Conceptualization, M.W.H., R.R.G. and L.R.B.; methodology, M.W.H., R.R.G. and L.R.B.; software, M.W.H., R.R.G. and L.R.B.; validation, M.W.H., R.R.G. and L.R.B.; formal analysis, M.W.H. and L.R.B.; investigation, M.W.H. and L.R.B.; resources, M.W.H. and L.R.B.; data curation, M.W.H. and L.R.B.; writing—original draft preparation, M.W.H. and L.R.B.; writing—review and editing, M.W.H. and L.R.B.; visualization, M.W.H. and L.R.B.; supervision, M.W.H. and L.R.B.; project administration, L.R.B. All authors have read and agreed to the published version of the manuscript.

## Funding

This research received no external funding.

### Institutional Review Board Statement

The animal study protocols were approved by the Institutional Animal Care and Use Committee (IACUC) of North Carolina State University for Experiment 1 and by the IACUC of The Ohio State University for Experiment 2. All birds were handled and euthanized according to the approved protocols.

### Informed Consent Statement

Not applicable.

### Data Availability Statement

The 16S rRNA gene sequencing data from this study are available in the NCBI Sequence Read Archive (SRA). Experiment 1 data are under BioProject accession PRJNA1467713.

Experiment 2 data are under BioProject accession PRJNA552855.

## Acknowledgments

The authors would like to thank the Prestage Department of Poultry Science for allowing us to conduct this study and Nivedita Pareek, MS at UNC School of Medicine, Chapel Hill for her insights in interpreting the 16S rRNA sequencing data.

## Conflicts of Interest

The authors declare no conflicts of interest.

## AI Use Disclosure

No artificial intelligence tools were used in any way for preparation of this manuscript.

